# Neural pathways for audiovisual integration and their reorganization in dyslexia

**DOI:** 10.64898/2026.12.14.773934

**Authors:** Katarzyna Jednoróg, Agnieszka Glica, Artur Marchewka, Pawel J. Matusz, Miroslaw Wyczesany

## Abstract

Audiovisual perception arises from coordinated interactions across distributed cortical networks, but the architecture of these interactions and their reorganization in dyslexia remain unclear. Here we show, using directed connectivity of electroencephalographic signals on reconstructed cortical sources in 87 adolescents and young adults, 44 with dyslexia, that audiovisual integration follows a two-stage organization. Early interactions (25–125 ms) are sparse and link visual, superior temporal and prefrontal cortices. Later connectivity (100–200 ms) is dense in both the alpha and beta bands, with visual cortex as the main source, auditory cortex mainly the recipient and superior temporal cortex the principal hub. This canonical network exceeds permutation-based chance levels and supports a multiple-pathways model. Candidate differences in dyslexia, including sex-associated ones, are exploratory: typical readers show additional audiovisual-specific connections involving visual, superior temporal and prefrontal cortices, whereas control males and dyslexic females show additional projections involving superior temporal cortex. Connectivity from right prefrontal to left superior temporal cortex is associated with the behavioral benefit of multisensory integration: positively in groups where this connection is audiovisual-specific (control males, dyslexic females) and negatively in the others. This suggests that the behavioral relevance of prefrontal-to-temporal signaling depends jointly on diagnosis and sex.

## INTRODUCTION

How the human brain integrates auditory and visual information to support coherent perception and behavior is a fundamental and still unresolved question in neuroscience (Talsma et al. 2010; De Meo et al. 2015; Murray et al. 2016; Gao et al., 2023). Competing models have emphasized either direct interactions between early sensory cortices (e.g., V1– A1 coupling, supported by monosynaptic connections in primates; Falchier et al., 2002; Rockland and Ojima, 2003; Majka et al., 2019; Beer et al., 2011; Murray et al., 2016); the role of subcortical areas (Meredith and Stein, 1996; Cappe et al., 2009); convergence in higher-order association regions such as the superior temporal cortex (STC; van Atteveldt et al., 2004; Beauchamp et al., 2004; Baum et al., 2012; Zhang et al., 2025) and prefrontal cortex (Fuster et al., 2000); or the coordinated engagement of these routes within a multiple-pathways framework (e.g., Senkowski & Engel, 2024; Gao et al., 2023). Although functional neuroimaging and electrophysiology have provided support for each of these accounts (e.g., Peelle et al., 2022; Raij et al., 2024), a critical limitation of prior work is the reliance on undirected connectivity measures, which cannot distinguish feedforward from feedback signaling, or on univariate activation analyses that conflate regional engagement with directional information flow. What has been lacking is a temporally and spectrally resolved test of directed interactions capable of adjudicating among competing models of audiovisual (AV) integration. AV integration requires not only linking information across sensory systems but also across timescales, as hierarchical cortical networks with distinct intrinsic timescales and oscillatory frequency bands coordinate information routing, prediction, and attentional selection through interactions between bottom-up and top-down processes (Senkowski & Engel, 2024).

Learning to read in alphabetic languages requires learning and automatizing the AV correspondence between letters and speech sounds (e.g., Blomert, 2011; Froyen et al., 2009). Fluent reading depends on associating a visual symbol with its phonological counterpart quickly and reliably enough that this mapping becomes largely automatic (Beck et al., 2025). For some children with developmental dyslexia, this automatization process is markedly more difficult (Blau et al., 2010; Plewko et al., 2018). Dyslexia is characterized not only by phonological deficits (Hulme & Snowling, 2009; Dębska et al., 2022) but indeed also by atypical multisensory processing (Hahn et al., 2014), including for non-linguistic stimuli (Harrar et al., 2014; Glica et al., 2024), and by impaired AV associative learning beyond the linguistic domain (Pasqualotto et al., 2026). Converging evidence points to a wide range of atypical AV processing linked to dyslexia: reduced activation in the left STC (Yan et al., 2021; Richlan, 2020), disrupted functional coupling between temporo-parietal and occipito-temporal cortices (Turker et al., 2023; Frei et al., 2025), and altered electrophysiological responses in tasks involving AV perception (Kronschnabel et al., 2014; Glica et al., 2024). Most of this evidence concerns the left hemisphere and linguistic tasks. However, one meta-analysis has shown that AV pairings involving simple stimuli such as flashes and beeps engage bilateral STC (Gao et al., 2023); also, right STC is sensitive to AV synchrony (Noesselt et al., 2012). It remains unclear whether these neural differences in dyslexia reflect a failure to engage canonical integration pathways or the recruitment of alternative compensatory routes (Klimovich-Gray et al., 2026). Moreover, sex may be a critical but underexplored factor in this research area. Recent behavioral and neural findings suggest that males and females with dyslexia differ in both the extent and the mechanisms of AV deficits, with only males presenting altered AV performance (Glica et al., 2024), and neurobiological sex differences in dyslexia are increasingly recognized as a relevant source of individual variation (Krafnick & Evans, 2019; Taskov & Dushanova, 2025).

A key challenge in understanding the brain pathways of multisensory integration is that standard functional connectivity measures, such as coherence, provide symmetrical estimates and cannot capture the direction of information flow between low- and high-level regions (Kaminski & Blinowska, 1991; Sakkalis, 2011). Directional measures such as the Directed Transfer Function (DTF) offer a solution. Based on Granger causality and multivariate autoregressive modeling, DTF estimates frequency-specific interactions, enabling the dissociation of feedforward and feedback influences within large-scale cortical networks (Blinowska, 2011). Faster oscillations can serve short processing time windows, whereas slower rhythms offer longer integration windows that are thought to characterize the processing in higher-order areas, facilitating integration across distributed networks (Senkowski & Engel, 2024). Contemporary evidence challenges a strict mapping of gamma to bottom-up and alpha/beta oscillations to top-down signaling, revealing that both feedforward and feedback interactions may involve low-frequency carriers, with directionality mediated via cross-frequency coupling patterns. For instance, effective connectivity from the auditory cortex to superior temporal sulcus (STS) predominates at frequencies below 20 Hz, while feedback from STS to the auditory cortex is most evident above 20 Hz (Kayser & Logothetis, 2009). Recent work using DTF and adaptive DTF in EEG has further demonstrated the feasibility and sensitivity of this approach for characterizing multisensory network dynamics (Bröhl & Kayser, 2025). By quantifying asymmetries in frequency-specific information transfer, DTF allows us to relate directed interactions to a recent multi-timescale framework proposing that oscillatory dynamics spanning wide frequency bands jointly mediate the hierarchical structuring, integration, and selection of multisensory information across cortical networks (Senkowski & Engel, 2024). While this framework proposes a frequency-dependent organization of interactions across cortical hierarchies, its empirical validation using DTF measures remains limited. Moreover, whether and how this multi-timescale architecture is preserved or reorganized in neurodevelopmental disorders associated with multisensory processing difficulties such as developmental dyslexia, has not been examined.

Here, we present a secondary analysis of EEG data reported in Glica et al. (2024), in which event-related potentials and behavioral multisensory integration were examined in a simple AV detection task. Applying DTF analyses on reconstructed cortical sources to the same dataset, we extend those findings using a condition-by-group-by-sex design in a sample of 87 Polish adolescents and young adults (44 with developmental dyslexia and 43 typical readers (age matched control group), with 21 to 22 participants in each group-by-sex cell, see Table S1). We address three questions that prior work has left unresolved. First, what is the canonical architecture of AV integration in terms of the direction, timing, and frequency of cortical information flow? Second, how is this architecture reorganized in dyslexia - does it reflect a failure of superior temporal engagement, a shift toward prefrontal-driven pathways, or both? Third, are these reorganizations sex-specific, and do females recruit compensatory networks that can explain their lack of the behavioral multisensory deficits that are observed in males? By providing the first temporally and spectrally resolved account of directed AV connectivity and its disruption in dyslexia, this study offers a mechanistic framework for understanding how large-scale network interactions shape both typical and atypical multisensory perception. In brief, we show that AVintegration relies on a two-stage organisation in which visual cortex is the main source of AV-specific connections, auditory cortex mainly a recipient and superior temporal cortex a hub of the network. This canonical network exceeds permutation-based chance levels. Candidate group- and sex-associated differences in dyslexia, frequently involving superior temporal cortex, do not exceed chance levels and are exploratory. Right-prefrontal-to-left-superior-temporal connectivity relates to behavioral benefit of multisensory integration in opposite directions in dyslexic and typical readers, in both sexes.

## RESULTS

### Pathways involved in AV integration

We first characterized the canonical architecture of AV integration across all participants, analyzing directed EEG connectivity between eight ROIs (based on Gao et al, 2023): bilateral primary visual (LV1, RV1), primary auditory (LA1, RA1), superior temporal (LSTC, RSTC), and prefrontal (LPFC, RPFC) cortices. We estimated DTF in two narrow time windows (early: 25–125 ms; late: 100–200 ms) and two frequency bands (alpha: ∼8–12 Hz; beta: ∼15–30 Hz) relative to stimulus onset (see Materials and Methods for full details). We first identified AV-specific connections (conjunction of significant AV > V and AV > A contrasts) across all participants, regardless of group, to characterize the canonical architecture of AV integration. Following Gao et al. (2023), who identify audiovisual integration with the conjunction criterion, we use “AV integration” to denote this AV-enhanced connectivity. Because DTF values reflect the spectral properties of a joint multivariate system rather than additive signal components, supra-additivity testing (AV > A + V) is not directly applicable here (see Materials and Methods).

In the early time window (25–125 ms), AV-specific connectivity was limited to a small number of connections. In the alpha band, a single connection showed AV-specificity: LV1→RSTC. In the beta band, AV-specificity was present for LV1↔RSTC, LV1→LSTC and LSTC→LPFC.

In the later time window (100–200 ms), AV-specific connectivity involved a substantially larger number of connections across both frequency bands, some of them showing bi-directional properties. In the alpha band (38 connections), AV-specificity was observed for: LA1↔LSTC, LA1↔LV1, LA1↔RSTC, LA1↔RV1, LPFC↔RPFC, LPFC↔RSTC, LPFC↔RV1, LSTC↔LV1, LSTC↔RA1, LSTC↔RPFC, LSTC↔RV1, RA1↔RSTC, RPFC↔RSTC, RPFC↔RV1, LPFC→RA1, LSTC→LPFC, LSTC→RSTC, LV1→LPFC, LV1→RA1, LV1→RPFC, LV1→RSTC, RPFC→RA1, RV1→RA1, and RV1→RSTC. In the beta band (26 connections), AV-specific connections included: LA1↔LV1, LA1↔RSTC, LA1↔RV1, LPFC↔LSTC, LPFC↔RV1, LSTC↔LV1, LV1↔RPFC, RA1↔RV1, RSTC↔RV1, LPFC→RA1, LSTC→RSTC, LV1→LPFC, LV1→RA1, LV1→RSTC, LV1→RV1, RSTC→LPFC, and RV1→LSTC. For visualization of the main results, see Figure 1, and for full statistical results, including comparisons across the controls vs. individuals with dyslexia, see Supplementary Data 1.

**Figure 1.**
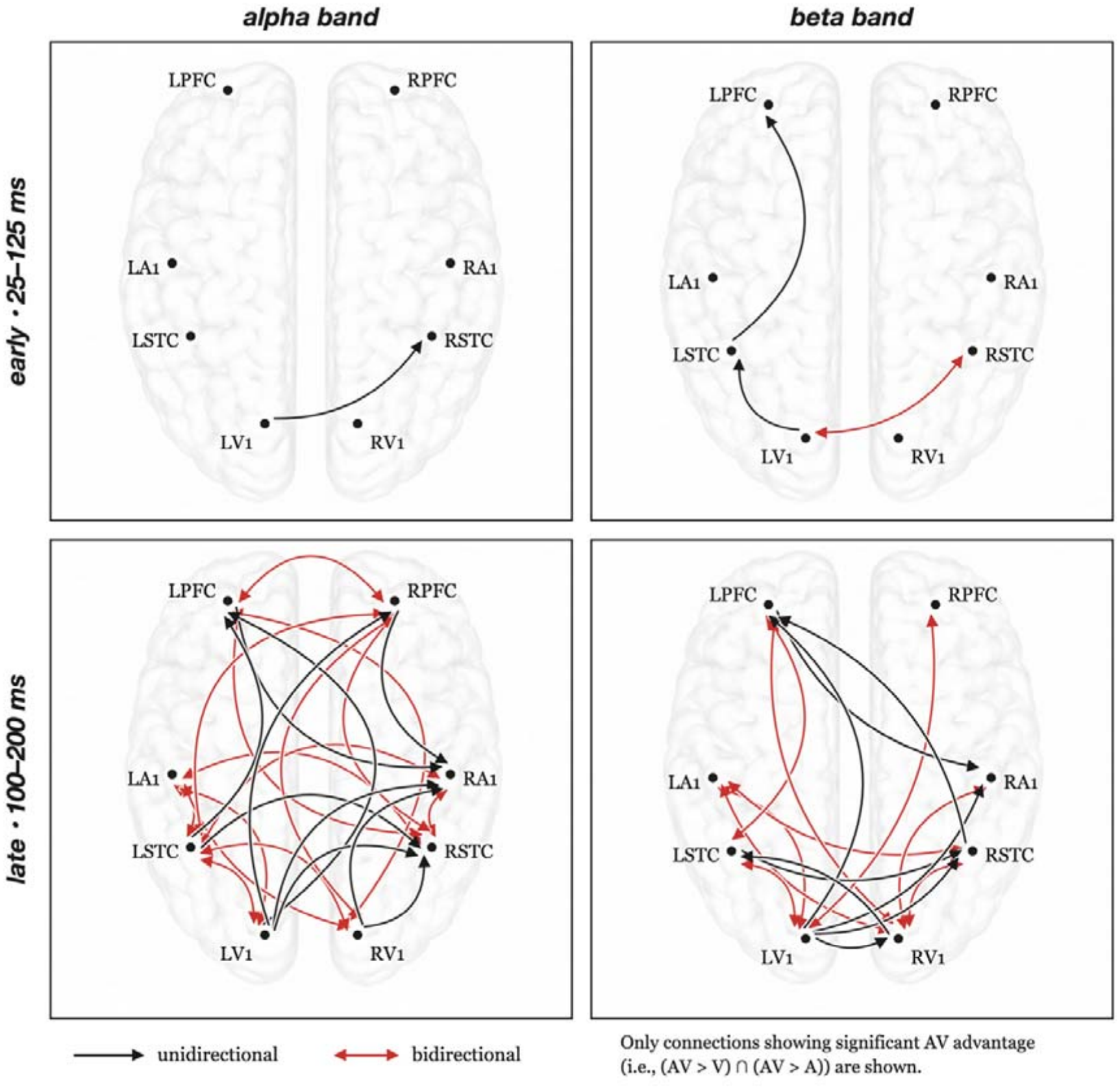
Pathways supporting AV integration. Connections showing higher connectivity for AV than for A and for AV than for V, i.e., (AV > V) ∩ (AV > A). In the early alpha window, the single AV-specific connection did not exceed the permutation-based chance baseline.

This canonical AV-integration network was validated against a permutation-based null distribution, generated by permuting condition labels within each participant, separately within each time window × frequency band (1,000 permutations per time window × frequency band; see Materials and Methods and Supplementary Materials). The observed number of AV-specific connections robustly exceeded this chance baseline in the early beta window (4 connections; null mean 0.07), the late alpha window (38; null mean 0.06) and the late beta window (26; null mean 0.09) (all p < .001; Figure S1). In the early alpha window, the single AV-specific connection (LV1→RSTC) did not exceed the chance baseline (null mean 0.08; p = .077) and should therefore be interpreted with caution.

### Pathway alterations in dyslexia

Having established the canonical AV integration network, we next examined how this architecture is reorganized in dyslexia, and test whether these reorganizations are sex-specific. As visible in Figure 2 and Supplementary Data 1, we observed pathways showing AV-specificity only in the control group, as well as pathways showing AV-specificity only in dyslexic females or control males.

**Figure 2.**
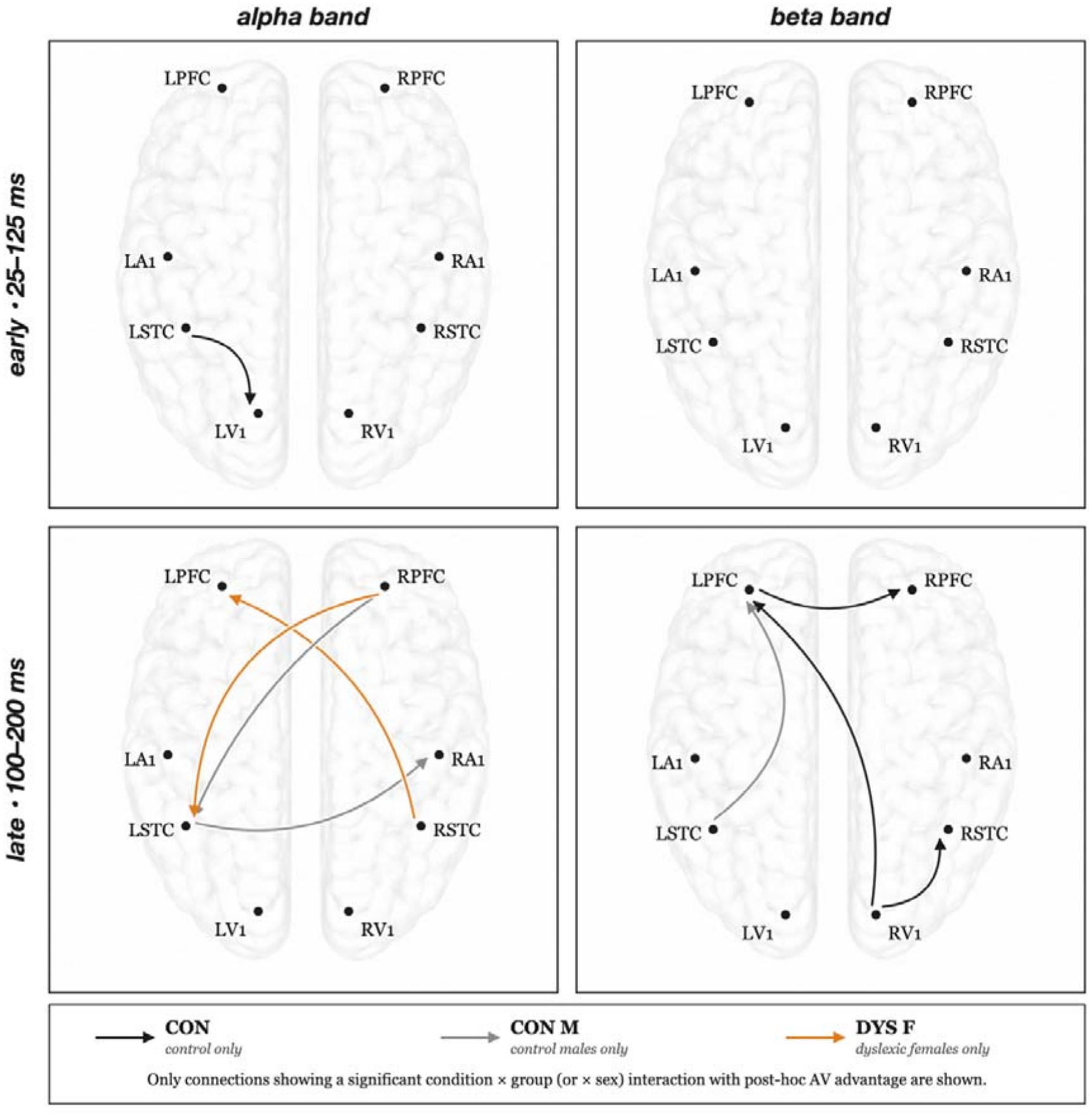
Alteration of pathways supporting AV integration in dyslexia. Black: pathways showing AV-specificity only in the control group (CON); no pathway showed AV-specificity only in the group with dyslexia. Grey: pathways showing AV-specificity only in control males (CON M). Orange: pathways showing AV-specificity only in females with dyslexia (DYS F). These patterns did not exceed permutation-based chance levels and are exploratory.

Namely, in the early time window, a significant condition × group interaction was found for LSTC→LV1 in the alpha band (F(2, 157.46) = 6.76, p = .002, η2p = 0.079), with an AV-specificity present only in controls (typical readers). In the later time window, significant condition × group interactions were found only in the beta band for LPFC→RPFC (F(2, 162.81) = 3.36, p = .037, η2p = 0.040), RV1→LPFC (F(2, 162.79) = 3.92, p = .022, η2p = 0.046) and RV1→RSTC (F(2, 161.01) = 3.06, p = .050, η2p = 0.037), with an AV-specificity present only in typical readers for all three connections. No connection showed AV-specificity exclusively in the dyslexic group. For connections showing a significant condition × group interaction, but not meeting the conjunction criterion see Table S2a.

Additionally, four connections showed significant condition × group × sex interactions followed by a significant condition × group interaction within one sex and AV-specificity in only one group (3 in the late alpha window and 1 in the late beta window). In the late alpha window, for LSTC→RA1 (F(2, 159.95) = 5.59, p = .004, η2p = 0.065), a significant condition × group interaction in males (F(2, 79.22) = 5.24, p = .007, η2p = 0.117) revealed an AV-specificity only in control males. For RSTC→LPFC (F(2, 155.49) = 7.90, p < .001, η2p = 0.092), a significant condition × group interaction in females (F(2, 73.54) = 8.45, p < .001, η2p = 0.187) revealed an AV-specificity only in dyslexic females. RPFC→LSTC (F(2, 159.98) = 10.07, p < .001, η2p = 0.112) showed both patterns: a significant condition × group interaction in males (F(2, 82.31) = 9.30, p < .001, η2p = 0.184) revealed an AV-specificity only in control males, and a significant condition × group interaction in females (F(2, 77.61) = 3.25, p = .044, η2p = 0.077) revealed an AV-specificity only in dyslexic females. In the late beta window, LSTC→LPFC (F(2, 158.25) = 3.20, p = .043, η2p = 0.039) showed an AV-specificity only in control males (condition × group interaction in males: F(2, 82.60) = 3.15, p = .048, η2p = 0.071). For connections showing a significant condition × group × sex interaction, but not meeting other criteria, i.e., condition × group effect in a particular sex or the conjunction criterion, see Table S2b.

To assess whether these group- and sex-specific patterns exceed what would be expected by chance from testing 56 connections within each time window × frequency band, we validated each connection against a permutation-based null distribution, generated by permuting group (for condition × group) or joint group × sex (for condition × group × sex) labels across participants, separately within each time window × frequency band (1,000 permutations each; see Materials and Methods, and Supplementary Materials). The condition × group patterns did not exceed this permutation-based chance baseline in any time window × frequency band (all p ≥ .329; Figure S1). The late beta window came the closest, with an observed count of 3 connections against a null mean of 2.03 (p = .329). The condition × group × sex pattern likewise did not exceed the chance baseline in the late alpha window (3 connections observed against a null mean of 1.28; p = .133; Figure S1) or in any other window (all other p ≥ .667). We therefore report the condition × group and condition × group × sex patterns as candidate, exploratory findings.

### Brain-behavior correlations

As reported in Glica et al. (2024), the magnitude of multisensory integration (i.e., the response-time benefit from AV input beyond that predicted by independent unisensory processing, quantified as the AUC of race model violation, see Materials and Methods) was reduced in dyslexic males, compared to all other groups (see Figure 3A), and this magnitude was positively correlated with pseudoword reading performance in males (partial r = .37, p = .017, N = 44, controlling for age and nonverbal IQ). In females no similar correlation was found (partial r = -.01, p = .956, N = 43; see Figure 3B). A formal test of whether these two correlations differ (Fisher’s r-to-z test) was not significant (z = 1.72, p = .085).

**Figure 3.**
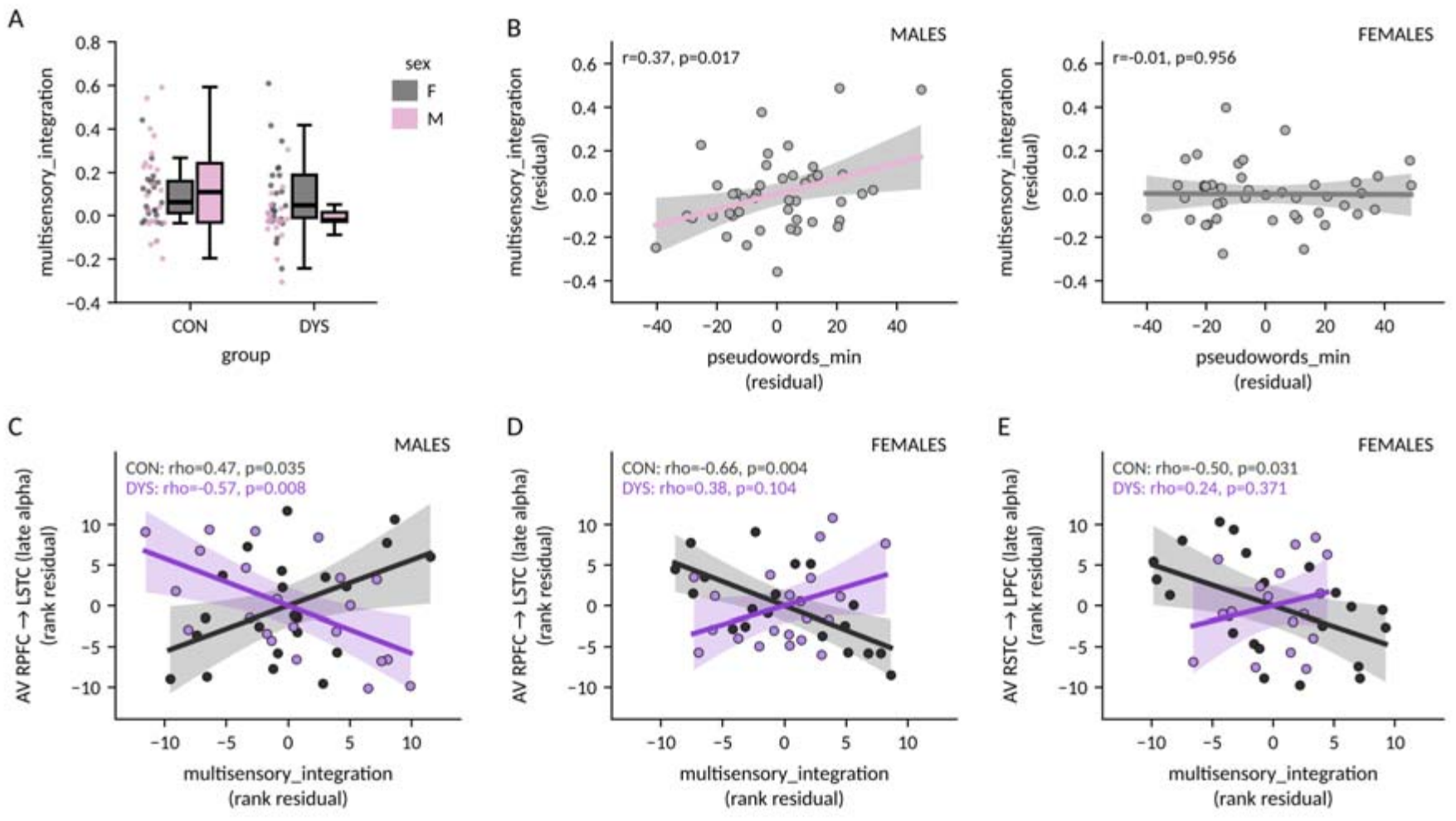
Multisensory integration and connectivity in typical readers and readers with dyslexia. A) The magnitude of multisensory integration is lower in dyslexic males (N = 87: 21 control females, 22 control males, 22 dyslexic females, 22 dyslexic males); boxes show the median (center line) and interquartile range, whiskers extend to the most extreme values within 1.5 × the interquartile range, and dots are individual participants; group differences are tested in Glica et al. (2024). B) Multisensory integration magnitude correlates with pseudoword reading in males (n = 44) but not in females (n = 43); both variables are residuals adjusted for age and nonverbal IQ, lines are least-squares fits, grey bands are 95% confidence intervals, and r and p are partial Pearson correlations (two-sided, uncorrected). C) The strength of the RPFC→LSTC connection (late time window, alpha band) in the AV condition is positively related to the behavioral multisensory integration advantage in control males (n = 22) and negatively in males with dyslexia (n = 22). D) The same connection shows a negative association in control females (n = 19) and a positive, non-significant association in females with dyslexia (n = 21). E) The RSTC→LPFC connection (late time window, alpha band) is negatively related to the multisensory integration advantage in control females (n = 21), but not in females with dyslexia (n = 18). In C–E, values are rank residuals adjusted for age and nonverbal IQ within groups, lines are least-squares fits with shaded 95% confidence intervals, and rho and p are partial Spearman correlations (two-sided, uncorrected).

At the neural level, we tested brain-behavior correlations for two families of connections: (i) three connections: LPFC→RPFC, RV1→LPFC, RV1→RSTC showing a significant condition × group interaction in the late beta-band window (the closest to exceeding a permutation-based chance baseline), and (ii) three connections: LSTC→RA1, RPFC→LSTC, RSTC→LPFC showing a significant condition × group × sex interaction in the late alpha-band window (the closest to exceeding the chance baseline). As neither family exceeded the chance baseline, all correlation results are exploratory. Within each family, we tested correlations with pseudoword reading and multisensory integration magnitude in males and females, using three complementary approaches: partial Spearman correlations controlling for age, nonverbal IQ, and group (pooling across group); partial Spearman correlations computed separately within each group; and Fisher’s r-to-z tests comparing the relevant partial Spearman correlations directly. Benjamini-Hochberg FDR correction was applied across the connections of each family (three in each family), separately for each behavioral outcome and sex (pooled correlations and between-group Fisher tests), additionally for each group (within-group correlations), and, for the between-sex Fisher tests, for each behavioral outcome (pooled comparison) and, additionally, for each group (within-group comparisons). Results for all six connections are reported in Supplementary Table S3.

For the late beta-band condition × group family, no association with pseudoword reading or multisensory integration magnitude survived FDR (all pFDR ≥ .057). he late alpha-band RPFC→LSTC connectivity was associated with multisensory integration magnitude in opposite directions in the two groups, in both sexes (Figure 3C, D). In males, the association was positive in control males (rho = .47, p = .035, pFDR = .106, N = 22) and negative in dyslexic males (rho = −.57, p = .008, pFDR = .024, N = 22; Fisher’s z = −3.40, p < .001, pFDR = .002). In females, the pattern was reversed: negative in control females (rho = −.66, p = .004, pFDR = .011, N = 19) and positive, but not significant in dyslexic females (rho = .38, p = .104, pFDR = .311, N = 21; z = 3.30, p = .001, pFDR = .003). These opposite signs explain why the pooled correlations, which control for group, were close to zero (males: rho = .03, p = .86; females: rho = −.22, p = .19). The correlation of this connection with multisensory integration also differed between the sexes within each group (control males vs. control females: z = 3.64, p < .001, pFDR = .001; dyslexic males vs. dyslexic females: z = −3.04, p = .002, pFDR = .007). For RSTC→LPFC, multisensory integration magnitude was negatively associated with connectivity in control females (rho = −.50, p = .031, pFDR = .046, N = 21; Figure 3E) but not in dyslexic females (rho = .24, p = .37, N = 18), a between-group difference that did not survive correction (z = 2.11, p = .035, pFDR = .052). Neither of the two connections showing AV-specificity only in dyslexic females (RPFC→LSTC and RSTC→LPFC) was significantly associated with pseudoword reading or multisensory integration magnitude within dyslexic females.

## DISCUSSION

In this study, we delineated the canonical architecture underlying audiovisual (AV) integration in the human brain during a simple detection task, and explored how this architecture differs in developmental dyslexia, including sex-associated differences, and how directed connectivity relates to inter-individual differences in behavioral multisensory integration and reading performance.

Our findings reveal a temporally organized pattern of directed functional connectivity consistent with a two-stage organization of AV integration. In the early time window (25–125 ms), AV-specific connectivity was sparse, involving a small set of connections between early visual, superior temporal, and prefrontal cortices mainly in the beta band. In the late time window (100–200 ms), AV-specific connectivity expanded substantially (26 beta and 38 alpha connections), with somewhat different patterns across frequency bands: beta-band connectivity featured a high proportion of connections originating in the primary visual cortex (46%, where in general the V1 ROIs accounted for 25% of all possible directed connections). Alpha-band connections formed a larger and more reciprocal network (74% of connections formed reciprocal pairs, versus 69% in the beta band; 32% of the late alpha-band connections originated in V1) without a single dominant region. The right superior temporal cortex was more often a target than a source of the AV-specific connections, in both bands (4 in-degree vs. 3 out-degree in the beta band; 7 vs. 4 in the alpha band), compatible with its convergence-zone role. Overall, V1 ROIs were the source of 27 of the 69 AV-specific connections but the target of only 15, whereas the primary auditory cortex was mainly a recipient (16 incoming vs. 10 outgoing connections) and sent none to the prefrontal cortex (0 of 8). This temporal progression - from sparse early interactions to a large-scale late network in both frequency bands - is consistent with a hierarchical architecture in which rapid, spatially constrained processing is followed by distributed coordination across cortical networks. Of note, these characterizations are descriptive, based on counts of connections meeting the AV-specificity criteria and their interpretation should be appropriately cautious.

The sparse early interactions are consistent with early cross-modal coupling between sensory and higher-order association areas reported within the first 100 ms after stimulus onset, associated with AV benefits in simple perceptual tasks (Cappe et al., 2010; Raij et al., 2024). Compared to this work, we find that AV-specific connections in this early time window are sparse. Importantly, the directed nature of our measure allows us to describe the direction of these dependencies: the primary visual cortex was both a source (LV1→RSTC and LV1→LSTC) and a target (RSTC→LV1) of early connections, and its only reciprocal connection was with right superior temporal cortex (beta band). This pattern is compatible with feedforward-like as well as feedback-like or lateral interactions involving early visual cortex, although the DTF indexes direction-related statistical dependence and does not establish evidence for direct anatomical projections. Although some AV integration effects can occur within the first 70 ms (reviewed in De Meo et al., 2015), our results suggest that AV-specificity in simple detection tasks may involve lateral and feedback connections in addition to feedforward ones - which would fit the well-documented sensitivity of even such early AV effects to top-down attention (e.g., Matusz & Eimer, 2011; Morís Fernández et al., 2015; Turoman et al., 2021a, 2021b). The subsequent large-scale network, particularly the extensive alpha band connectivity observed in the later window, is consistent with a multiple-pathways model of audiovisual integration (Gao et al., 2023), in which direct sensory–sensory interactions co-exist with top-down and lateral connections, all converging in higher-order association areas. Our results thus relate to the prior findings of a direct V1–A1 coupling (Falchier et al., 2002; Rockland & Ojima, 2003) and higher-order convergence in superior temporal cortex (e.g., Baum et al., 2012), in that functional dependencies consistent with both pathways were observed during our perceptual task involving AV integration at distinct temporal and spectral scales. That V1, rather than A1, was the main source suggests that, in this simple detection task, AV-specific interactions were organized around outputs from visual cortex toward auditory, superior temporal and prefrontal regions, which acted as sites of convergence, rather than around auditory outputs. Because AV-specificity required AV to exceed both unisensory conditions, this pattern implies that the concurrent sound increased the influence of visual cortex on these regions, in line with reports of auditory modulation of visual cortex (Romei et al., 2012; Mercier et al., 2013). As the late window precedes the speeded response, these dependencies may also contribute to faster detection of redundant AV targets (e.g., Mercier et al., 2015).

The late network connectivity differed only modestly between frequency bands: alpha-band interactions were more numerous and somewhat more often reciprocal, whereas beta-band interactions more often originated in the primary visual cortex. Whether frequency bands can be mapped onto feedforward and feedback influences has been and continues to be hotly debated. Some studies assign gamma to feedforward, and alpha–beta, largely below ∼20 Hz, to feedback influences (van Kerkoerle et al., 2014; Fontolan et al., 2014; Bastos et al., 2015; Michalareas et al., 2016; Senkowski & Engel, 2024; Stecher et al., 2025), with alpha appearing to be the more consistent feedback carrier and beta serving additional roles (Stecher et al., 2025). Others argue that this mapping is not consistent across cortical areas and that rhythms are better described as frequency-specific networks than as channels for feedforward and feedback signals (Vinck et al., 2025). We therefore interpret the direction of the DTF-based dependencies as a ROI-level statistical direction and do not infer feedforward or feedback nature of propagations from frequency bands alone. What the current results from the two bands do suggest is a succession of timescales, with a beta-band dominating pattern in the early window and a larger alpha-band-network in the later window. These results are compatible with the multi-timescale framework, in which different frequency bands provide different processing time windows (Senkowski & Engel, 2024). Alpha-band activity has been linked to the temporal window of audiovisual integration, with sounds resetting and slowing visual alpha rhythms (Xu et al., 2025), and beta-band activity in the posterior temporal cortex to audiovisual processing, including phase resetting for synchronous stimuli (Li & Noguchi, 2025). Since we used 100-ms long analysis windows, slower rhythms (delta–theta) could not be analyzed here reliably and so our results cannot offer insights into their respective roles.

Four connections showed AV-specificity exclusively in typical readers (LSTC→LV1 in the early alpha band, and LPFC→RPFC, RV1→LPFC and RV1→RSTC in the late beta band), whereas no connection showed AV-specificity only in readers with dyslexia. These condition × group patterns did not exceed the permutation-based chance baseline in any time window × frequency band and are therefore treated as exploratory. Two of the four connections lacking AV-specificity in dyslexic readers originate in right primary visual cortex and target prefrontal (RV1→LPFC) or right superior temporal cortex (RV1→RSTC), the latter a net recipient of AV-specific connections in the canonical network. If replicated, this pattern would align with prior evidence of atypical multisensory processing (Harrar et al., 2014) and reduced STC engagement in dyslexia (Yan et al., 2021; Richlan, 2020), and would suggest that the direction of information flow from visual cortex toward integrative regions may be altered in this population. It is also consistent with fMRI evidence of weaker efferent connections from the visual to auditory cortex and from the auditory cortex to STS during audiovisual learning in children with poor reading skills (Frei et al., 2025), suggesting that disrupted information transfer toward integrative areas may characterize reading difficulties across ages and methods. Reduced superior temporal integration responses in dyslexia have been reported for audiovisual speech (Ye et al., 2017), and the left STC findings generally emerge from studies using linguistic tasks (Yan et al., 2021; Richlan, 2020). Our non-linguistic task instead points to the right STC, which is engaged in audiovisual integration of simple and non-speech stimuli (Gao et al., 2023).

Candidate sex-associated differences also emerged, each supported by a significant condition × group × sex interaction. In the late alpha window, RSTC→LPFC showed AV-specificity only in dyslexic females, RPFC→LSTC in dyslexic females and in control males, and LSTC→RA1 only in control males; in the late beta window, LSTC→LPFC showed AV-specificity only in control males. The number of such connections did not exceed the permutation-based chance baseline, so we are treating these patterns also as exploratory. Across both sets of patterns, the superior temporal cortex is prominent: 6 of the 8 connections with a candidate group- or sex-associated pattern involve an STC node (4 LSTC, 2 RSTC), which likely reflects its general role as a hub of the AV network. Within it, the left-STC patterns are consistent in direction: AV-specificity of its outputs toward visual, auditory and prefrontal regions was present in controls (LSTC→LV1) or control males (LSTC→RA1, LSTC→LPFC) but not in the corresponding dyslexic group. The only STC-sourced pattern specific to the dyslexic group was right-sided (RSTC→LPFC, dyslexic females), whereas left STC input to the same prefrontal region (LSTC→LPFC) was present only in control males. Speculatively, this could reflect a shift of STC-to-prefrontal drive from the left to the right hemisphere in dyslexia, in line with reduced left-lateralized temporo-parietal engagement (Richlan, 2020) and with less consistent reports of increased right-hemisphere activation that may be compensatory (Barquero et al., 2014; Yan et al., 2021).

In the exploratory brain-behavior analyses, the strength of RPFC→LSTC connectivity in the late alpha window was related to the behavioral benefit of multisensory integration, with opposite signs in different groups. The association was negative in dyslexic males and control females, and positive in control males and dyslexic females, although the positive associations did not survive correction for multiple comparisons. Typical readers and readers with dyslexia differed significantly in this association in both sexes. The sign followed the AV-specificity pattern: the association was positive in the two groups in which RPFC→LSTC was AV-specific (control males and dyslexic females) and negative in the two groups in which it was not (dyslexic males and control females). Thus, stronger RPFC→LSTC connectivity tended to accompany greater multisensory integration where the connection carried an AV-specific signal, and poorer integration where it did not, possibly reflecting less efficient integration. The behavioral relevance of this connection therefore appears to depend jointly on diagnosis and sex, rather than reflecting a general prefrontal over-engagement that is either beneficial or costly. Greater right prefrontal activation during phonological processing has been linked to later reading gains in dyslexia (Hoeft et al., 2011), and whether prefrontal hyperactivation reflects a deficit or compensation (Richlan, 2020) may therefore depend on the direction of information flow, the hemisphere, and sex. Neither RSTC→LPFC, nor RPFC→LSTC was significantly associated with multisensory integration or pseudoword reading within dyslexic females, so these connections do not account for the preserved multisensory benefit in their behavior (Glica et al., 2024). The sex-associated differences accord with broader evidence for sex differences in the neural organization of reading and multisensory processing (Krafnick & Evans, 2019; Taskov & Dushanova, 2025; Müller-Axt et al., 2025).

Several limitations of the present study should be acknowledged. First, our paradigm employed simple non-linguistic AV stimuli, limiting generalizability to linguistic audiovisual processing such as letter–speech sound integration. While this approach allowed us to examine alterations in relatively basic AV integration mechanisms, linguistic stimuli may be even more sensitive to dyslexia-specific reorganization and compensatory processes. Thus, the present findings cannot determine whether the same connectivity alterations characterize audiovisual language processing, or whether additional pathways are recruited when orthographic and phonological information must be integrated. Future studies directly comparing linguistic and non-linguistic audiovisual tasks within the same participants will be particularly informative for distinguishing domain-general multisensory alterations from multisensory mechanisms specifically related to reading and language. At the same time, the consistency of connection patterns across simple and naturalistic stimuli reported by other researchers (Raij et al. 2000, 2024) suggests that at least part of the network architecture identified here may generalize across stimulus domains. Second, AV responses were faster and occurred more often in the time-range preceding 200 ms, compared to the unisensory responses (see Table S4). Thus, the effects observed in the late window may overlap with response preparation processes. However, a sensitivity analysis excluding trials with early responses (<200 ms) from the analyses within the late window (Table S5) showed that our key results were retained: the canonical network (38 late alpha and 32 late beta connections), the condition × group × sex interactions for all three late-alpha connections and the association between RPFC→LSTC connectivity and multisensory integration magnitude in dyslexic males. Nevertheless, these analyses were based on reduced and unbalanced trial numbers across conditions, thus they need to be interpreted with caution. Third, although individual T1-weighted MRI scans were used for source reconstruction where available, EEG-based source localization cannot fully eliminate spatial blurring between adjacent sources. Future studies using MEG or intracranial EEG would strengthen the spatial specificity of the directed connectivity findings. Relatedly, 14 of 87 participants (16%) lacked an individual T1-weighted scan and were modelled using a standardized template. This may have introduced additional source-localization errors for this subset. A sensitivity analysis excluding these participants (see Supplementary Materials) showed that again our key results were largely retained: the canonical AV network, the opposite-direction associations of RPFC→LSTC connectivity with multisensory integration magnitude and the classification of most sex-associated connections. Fourth, the data completeness also differed by group and sex (see Table S6): the dyslexic-female cell showed the highest rate of outlier-excluded connectivity values in three of the four time window × frequency band combinations, giving the least complete data in most analyses and reducing the power of tests within dyslexic females (e.g., N = 18 for RSTC→LPFC).

Lastly, EEG does not allow assessment of subcortical contributions to audiovisual integration. Structures such as the superior colliculus and thalamus play important roles in multisensory processing (Meredith & Stein, 1996; Cappe et al., 2009), and converging evidence points to sex-specific thalamocortical alterations in dyslexia: weaker connectivity between the left visual thalamus (lateral geniculate nucleus, LGN) and left visual cortex has been reported in males with dyslexia (Müller-Axt et al., 2017), as has reduced connectivity between the left auditory thalamus (medial geniculate nucleus, MGN) and motion-sensitive auditory cortex (Tschentscher et al., 2019), with more recent work implicating magnocellular LGN alterations in rapid naming deficits in males but not females with dyslexia (Müller-Axt et al., 2025). Whether the sex-specific cortical reorganization observed here is downstream of these subcortical differences or represents a partially independent mechanism cannot be determined from the present data and warrants investigation using neuroimaging methods with subcortical sensitivity. Finally, as this is a secondary analysis of a previously published dataset (Glica et al., 2024), the directed connectivity analyses were not preregistered. The group- and sex-specific effects, which did not exceed permutation-based family-wise chance levels, should therefore be confirmed in larger, preregistered cohorts.

## Conclusion

In sum, our study defines the canonical network supporting AV integration as a hierarchical, multi-stage system characterized by early sparse interactions linking visual, superior temporal, and prefrontal cortices, followed by widespread connectivity in both bands, with a relatively high proportion of visual-cortex-originating connections in the beta band and predominantly reciprocal coupling in the alpha band. In terms of direction, the primary visual cortex was the main source and the primary auditory cortex mainly a recipient of AV-specific connections, with superior temporal cortex as the principal hub. These findings support a multiple-pathways model of audiovisual integration and are broadly compatible with the recent multi-timescale framework (Senkowski & Engel, 2024). In dyslexia, exploratory analyses indicated candidate group- and sex-associated differences in the connections showing AV-specificity, frequently involving superior temporal cortex. However, these did not exceed permutation-based chance levels and require replication. The relation of prefrontal-to-left-superior-temporal connectivity to multisensory integration depended jointly on group and sex, and followed the AV-specificity of the connection: it was of positive sign in control males and, non-significantly, in dyslexic females, in whom the connection was AV-specific, and of negative sign in dyslexic males and control females, in whom it was not AV-specific. Together, these findings highlight the importance of directional interactions in large-scale brain networks for multisensory integration, suggest that sex is associated with how dyslexia is reflected in the multisensory network interactions, and provide a framework for studying and understanding AV integration and its disruption in developmental disorders.

## MATERIALS AND METHODS

### Participants

We recruited 88 Polish adolescents and young adults, comprising 44 individuals with developmental dyslexia (22 females) and 44 typical readers (22 females). One typical-reading female was excluded because of failed preprocessing, leaving 87 participants (control females 21, control males 22, dyslexic females 22, dyslexic males 22) aged 15.09–24.95 years (M = 19.5 years). All participants were right-handed, born at term, had normal or corrected-to-normal vision, no hearing impairment, and no history of neurological or psychiatric disorders. Intellectual functioning was assessed using the Polish version of the Stanford-Binet Intelligence Scale (SB5), and all participants had IQ > 80. Participants with dyslexia had a formal clinical diagnosis issued by psychological and pedagogical counseling centers. Ethical approval was granted by the Institutional Review Board of the University of Warsaw (reference number 2N/02/2021), and written informed consent was obtained from all participants (or their parents for minors).

### Task

The experimental paradigm was the redundant-target effect task (Glica et al., 2024). Testing took place in a dark, sound-attenuated and electrically shielded room; participants were seated with their heads stabilized on a chin rest, and continuous EEG was recorded throughout. They performed a simple reaction time task implemented in Presentation® (Version 20.1, Neurobehavioral Systems). On each trial, they detected either a visual event, an auditory event, or the simultaneous occurrence of both, and responded as quickly as possible with the right index finger using a single button. Visual stimulation consisted of a 60-ms long white flash displayed at fixation against a black background, whereas auditory stimulation consisted of a 60-ms long 1,000-Hz tone delivered binaurally through sound-isolating earphones. In AV trials, the two stimuli were presented synchronously.

Trials from the three conditions were intermixed randomly. The task comprised eight blocks, each containing 16 visual, 16 auditory, and 16 AV trials, together with two no-stimulus catch trials included to discourage anticipatory responses. Thus, participants completed 128 trials per experimental condition and 16 catch trials, for a total of 400 trials. Each trial started with a fixation cross displayed for 500 ms. This was followed by a variable blank interval of 1,000–2,500 ms, the 60-ms stimulus, and a further 1,000-ms long blank interval. The entire task lasted approximately 25 min, with 1-min rest periods between blocks. The paradigm was designed to quantify the behavioral benefit produced by redundant AV stimulation relative to unisensory stimulation; detailed behavioral analyses are reported in Glica et al. (2024).

### EEG recording

Signals were acquired at a 500 Hz sampling rate from 62 scalp electrodes and 2 ear electrodes with an actiCHamp Plus amplifier (Brain Products), controlled by BrainVision Recorder (version 1.22.0002). Electrodes were placed according to the extended 10-20 system, with Cz as the online reference. Impedances for all electrodes were maintained below 10 kΩ.

### MRI acquisition

Seventy-three out of 87 participants analyzed in the current study underwent MRI scanning. MRI data were acquired using Siemens 3T Trio system with a 32-channel head coil. Structural data were acquired using whole-brain 3D T1-weighted image (MP_RAGE, TI = 1100 ms, GRAPPA parallel imaging with acceleration factor PE = 2, voxel resolution = 1 mm^3^, dimensions = 256×256×176).

### Connectivity analysis

EEG preprocessing was performed using the Atlantis ASCT software toolbox (https://atlantis.psychologia.uj.edu.pl) (Wyczesany et al., 2025, Wyczesany et al., 2026). Filtering in a range of 2–47 Hz was carried out using the windowed sinc linear phase FIR filters (HP 2 Hz, order 1650; LP 48, order 550) and then segmented using a window of 0 to 1 sec relative to stimuli onset. Bad channels were detected with interquartile threshold for channel variance set to Q1/Q3 ± 7 IQR, calculated after temporal EOG-correction. Surviving original channels (without EOG correction) were re-referenced to the average of all remaining channels. The following trial-based artifact rejection consisted of extreme outlier removal (variance threshold set to Q1/Q3 ± 5 IQR), maximum trial difference (< 300 μV), and muscle contamination detection (spectral power in a 35- to 47-Hz frequency elevated over 20z). Remaining trials were decomposed with fastICA algorithm with deflation enabled and pow3 nonlinearity, and classified using two previously trained models (for topography and 8 signal features) into brain and non-brain independent components (ICs). The brain ICs were localized using their weight matrices with the minimum norm estimation method (MNE) with depth weighting set to 0.5 (Lin et al., 2006) and dynamic lambda regularization with SNR system value predetermined and set to 2. Individual T1 scans were used for 73 participants, while for 14 subjects SPM8 MRI templates were used for head modelling, as T1 scans were unavailable. Head models used the five-layer SImBIO volume conductor model (Vorwerk et al., 2018). ROIs signals were reconstructed as a sum of IC signals in the respective (closest) source dipole obtained as a product of the particular IC time course and the respective weight components separately for all spatial directions. Then, they were flattened by taking the first principal component derived from the three spatial components, to account for the dominant cortical dipole direction. Next, the leakage correction was applied using a symmetric multivariate orthogonalization procedure (Colclough et al., 2015) to control for potential zero-lag correlations between ROIs due to MNE spatial blurring. Finally, the resulting signals were downsampled to 125 Hz and normalized in terms of variance before the connectivity was estimated using the directed transfer function (DTF) with multi-trial autoregressive model fitting with the Yule-Walker method and the model order unified for all subjects and fixed to 7 (Wyczesany et al. 2026). MVAR model fit was quantified for each participant, condition and time window as the residual variance (Vr) retrieved from the diagonal of the noise covariance matrix (lower values indicate better fit). The number of trials entering the model is reported in Table S1 and MVAR model quality in Supplementary Table S7.

DTF was evaluated in two frequency bands: alpha (8–12 Hz) and beta (∼15–30 Hz). DTF and the related Partial Directed Coherence (PDC) have been shown to yield comparable results on both simulated and realistic EEG data (Korzeniewska et al., 2003; Astolfi et al., 2007), supporting the validity of this approach. Resulting DTF values were subject to interquartile outlier rejection using *k*=3 threshold (Adamczyk & Wyczesany, 2023).

### Time windows

Two time windows were selected for analysis: an early window (25–125 ms) and a late window (100–200 ms) relative to stimulus onset. This selection was guided by global field power (GFP) computed from the grand average across all conditions (visual-alone, auditory-alone, and multisensory) and corresponds to the P1 (56-82 ms) and N1 (98–196 ms) components reported by Glica et al. (2024). Additional constraints on data amount (available trials and window length) have been taken into account, which resulted in setting 100 ms windows (Blinowska, 2011). A later GFP window (196–384 ms, N2) was not analyzed, as it overlapped with behavioral responses and was therefore likely contaminated by motor activity.

### Regions of Interest

In the current study, we examined connectivity between eight regions of interest (ROIs): sensory regions: bilateral primary visual cortex (LV1 and RV1), bilateral primary auditory cortex (LA1 and RA1), and higher order association regions: bilateral superior temporal cortex (LSTC and RSTC), and bilateral prefrontal cortex (LPFC and RPFC). The MNI coordinates for the primary visual and auditory cortices were taken from the Juelich atlas: LV1 (-9.18, -85.86, 2.41), RV1 (14.09, -82.13, 2.62), LA1 (-38.69, -28.58, 11.71), and RA1 (40.50, -24.80, 11.43). The MNI coordinates for the superior temporal and prefrontal regions were taken from a recent meta-analysis of audiovisual integration (Gao et al., 2023), as these regions show reliable audiovisual integration effects: LSTC (-56, -42, 8), RSTC (60, -30, 10), LPFC (-42, 14, 26), and RPFC (48, 10, 20).

### Data Analysis

A standard approach in multisensory research involves testing for supra-additivity (AV > A + V) to establish genuine integration beyond linear summation. However, this criterion is not applicable to directed connectivity measures such as DTF. DTF values reflect the spectral properties of the joint multivariate autoregressive system fitted to all sources simultaneously; they do not represent additive signal components and cannot be decomposed into unisensory contributions. Arithmetic summation of DTF values across conditions would therefore be both mathematically meaningless and theoretically uninterpretable (Wyczesany et al., 2025; Kamiński & Blinowska, 1991). Accordingly, AV-specific connectivity was operationalized using a conjunction criterion - connectivity significantly higher during AV stimulation than during both A-alone and V-alone conditions (AV > A and AV > V). This conjunction criterion is a standard operational definition of audiovisual integration (Gao et al., 2023); it requires both unisensory contrasts because either alone could reflect unisensory differences.

For each of the 56 directed connections × 2 time windows × 2 frequency bands (224 models), we fitted a linear mixed model: DTF ∼ condition × group × sex + (1 | participant), by REML in R 4.3.3 (lme4 v1.1-35.1), with sum-to-zero contrast coding to preserve Type III marginality. Significance of fixed effects was assessed with Type III F-tests using Kenward-Roger denominator degrees of freedom (lmerTest v3.1-3, pbkrtest v0.5.2), the recommended small-sample correction for mixed models of this design. This model uses every available (participant, condition) observation for a given connection, rather than requiring a complete A/V/AV triad per participant.

To test the first aim of the study, i.e., the canonical architecture of audiovisual integration, we identified connections that showed a significant effect of condition (p < 0.007, corrected for the number of connections per ROI) and, simultaneously, higher connectivity for AV than V and A i.e. the conjunction approach (p < 0.05 for post-hoc comparisons of AV-specificity: AV > V and AV > A). To examine how AV pathways are altered in dyslexia, we identified connections showing a significant condition × group interaction and, at the same time, a significant AV > V and AV > A pattern in post-hoc comparisons in only one group (i.e., only in typical readers or in readers with dyslexia). Finally, to test for sex-specific alterations in dyslexia, we reported connections showing a significant condition × group × sex interaction, followed by a significant condition × group effect in a particular sex, and presenting a significant AV > V and AV > A pattern in post-hoc comparisons in only one group.

Because 56 connections were tested within each time window × frequency band, we additionally validated the number of connections meeting each of the above criteria against a permutation-based null distribution, generated separately for each research question and each time window × frequency band (i.e., against a family of 56 tests, matched to the pre-specified, time windows and frequency bands). For the canonical architecture, condition labels were permuted within each participant (1,000 permutations); for the dyslexia- and sex-specific reorganization analyses, group (and, for the sex-specific analysis, sex) membership was permuted across participants (1,000 permutations each), with the identical mixed model and conjunction criteria refit at every permutation.

The magnitude of multisensory integration was quantified as the area under the curve (AUC) calculated for the first four quantiles (15%) of the reaction time distribution, corresponding to the range over which Miller’s race model inequality (Miller, 1982) was significantly violated in the whole sample (p < 0.001; Glica et al., 2024). Briefly, when multisensory reaction times are faster than predicted by probability summation of unisensory inputs alone, the race model is violated, and genuine sensory integration is inferred. Larger AUC values indicate greater magnitude of multisensory integration.

### Brain behavior correlations

To examine the behavioral relevance of the identified connections showing significant condition × group or condition × group × sex interactions, we restricted our analyses to the two families of connections that came closest to exceeding a permutation-based chance baseline: the late beta-band condition × group family (100–200 ms; p = .329, the closest among the four condition × group families) and the late alpha-band condition × group × sex family (100–200 ms; p = .133, the closest among the condition × group × sex families). As neither family exceeded the baseline, these analyses are exploratory.

We performed partial correlations between connection strength in the AV condition and behavioral measures (magnitude of multisensory integration and pseudoword reading), separately for males and females, controlling for group, age and nonverbal IQ (magnitude of multisensory integration was positively correlated with age (r=0.39, p<0.001) and nonverbal IQ (r=0.24, p=0.026), while pseudoword reading correlated with age (r=0.26, p=0.017)). We additionally repeated these correlations within each group, and used Fisher’s r-to-z tests to formally compare the resulting correlation coefficients between groups and between sexes, with degrees of freedom adjusted for the partialed covariates. As connectivity values tend to follow the skewed distribution, we performed Spearman correlations, while partial Pearson’s correlations, controlling for age and nonverbal IQ, were used to test for correlation between the magnitude of multisensory integration and pseudoword reading. To correct for multiple comparisons, we used the Benjamini-Hochberg FDR procedure applied across the connections of each family, separately for each behavioral outcome and group. Brain-behavior analyses, Fisher tests and FDR correction were run in Python 3.13 (numpy 2.5.3, pandas 3.0.5, scipy 1.18.1, statsmodels 0.15.0, pingouin 0.7.0), and Figure 3 was drawn with matplotlib 3.11.2.

### Statistics and Reproducibility

The present work is a secondary analysis of an existing dataset (Glica et al., 2024); no new data were collected, and sample size was not predetermined for the present analyses. Of 88 recruited participants, 87 were analyzed; one participant was excluded because of failed preprocessing. Each participant contributed one DTF value per connection, time window, frequency band and condition (A, V, AV), estimated from that participant’s artifact-free trials (retained trials are given in Table S1). The analyses were not preregistered. DTF values removed by interquartile outlier rejection (k = 3) were treated as missing and the mixed models used all available observations (rates of exclusion are reported in Table S6). Fixed effects were tested with Type III F-tests and Kenward-Roger degrees of freedom; condition × group and condition × group × sex interactions were tested two-sided at p < .05, post-hoc AV > V and AV > A comparisons were one-sided paired t-tests (p < .05 each), and the canonical network additionally required a condition effect at p < .007. Because 56 connections were tested in each time window × frequency band, family-wise control was achieved with permutation tests (1,000 permutations per research question and window × band family; p = k/N) rather than with per-connection correction. Correlations were two-sided, with Benjamini-Hochberg false discovery rate correction as described above. Sensitivity analyses (excluding trials with early responses and excluding participants without an individual T1 scan) are reported in the Supplementary Materials. Analysis code and data are available as described under Data availability.

## Data availability

The data types used in this study are demographic and behavioral data, source-level directed transfer function (DTF) values for each connection, time window, frequency band and condition, and raw EEG recordings. The demographic, behavioral and DTF data of the 87 analyzed participants and the analysis code (R and Python) are stored in the Open Science Framework (OSF) repository (https://doi.org/10.17605/OSF.IO/WYSZU). The raw EEG data, originally reported in Glica et al. (2024), are stored at https://osf.io/k92sj/. The source data underlying Figures 1–3 are provided in Supplementary Data 2, and the full connection-level statistics in Supplementary Data 1.

## Author Contributions

Conceptualization: Katarzyna Jednoróg, Miroslaw Wyczesany; Investigation: Agnieszka Glica; Data curation: Agnieszka Glica, Katarzyna Jednoróg; Formal analysis: Katarzyna Jednoróg, Agnieszka Glica, Miroslaw Wyczesany; Visualization: Katarzyna Jednoróg, Artur Marchewka; Methodology: Miroslaw Wyczesany; Project administration: Katarzyna Jednoróg; Funding acquisition: Katarzyna Jednoróg; Writing – original draft: Katarzyna Jednoróg, Miroslaw Wyczesany, Pawel J. Matusz ; Writing – review and editing: Katarzyna Jednoróg, Agnieszka Glica, Artur Marchewka, Pawel J. Matusz, Miroslaw Wyczesany.

## Acknowledgements

We thank all the participants who took part in the current study. We also thank Julia Jurkowska for assistance with EEG data collection.

## IMPACT STATEMENT

Directed EEG connectivity reveals the canonical audiovisual integration network and provides exploratory evidence that prefrontal–temporal interactions relate to multisensory integration in opposite directions in dyslexic and typical readers, with different patterns in males and females.

