## Supplementary Information for "Neural pathways for audiovisual integration and their reorganization in dyslexia"

**Supplementary Materials**

Table S1. Participant characteristics - demographic, cognitive, and data-quality.

| **Characteristic** | **CON-F (N=21)** | **CON-M (N=22)** | **DYS-F (N=22)** | **DYS-M (N=22)** | **p (group)** | **p (sex)** | **p (group × sex)** |
| --- | --- | --- | --- | --- | --- | --- | --- |
| Demographics |  |  |  |  |  |  |  |
| Age (years) | 19.62 (3.57) | 19.54 (2.93) | 19.43 (3.68) | 19.40 (3.28) | .817 | .941 | .968 |
| Full-scale IQ | 110.48 (10.00) | 113.14 (9.79) | 104.18 (12.59) | 101.67 (11.23) | <.001 | .976 | .277 |
| Nonverbal IQ (scaled score) | 10.95 (2.54) | 12.32 (2.40) | 10.27 (2.99) | 10.14 (2.92) | .016 | .303 | .202 |
| Mother's education (years) | 16.43 (2.50) | 17.09 (2.02) | 16.57 (2.95) | 17.75 (4.29) | .542 | .163 | .694 |
| Father's education (years) | 17.05 (3.50) | 16.86 (3.07) | 15.81 (3.41) | 16.68 (2.64) | .311 | .615 | .442 |
| Adult Reading History Questionnaire | 24.86 (5.52) | 25.05 (9.44) | 53.27 (8.78) | 50.64 (11.59) | <.001 | .528 | .473 |
| Reading & cognitive measures |  |  |  |  |  |  |  |
| Word reading (words/min) | 138.48 (12.58) | 131.14 (12.37) | 103.36 (23.24) | 107.45 (18.48) | <.001 | .676 | .128 |
| Pseudoword reading (words/min) | 87.90 (18.80) | 79.14 (16.99) | 54.14 (13.48) | 56.45 (15.87) | <.001 | .371 | .118 |
| RAN objects | 28.33 (4.99) | 30.14 (4.40) | 32.00 (4.62) | 33.14 (5.84) | .003 | .175 | .756 |
| RAN colors | 29.76 (3.96) | 33.73 (6.15) | 36.73 (7.70) | 36.91 (7.09) | <.001 | .139 | .172 |
| RAN digits | 16.76 (3.28) | 16.55 (2.22) | 20.77 (4.10) | 19.64 (5.18) | <.001 | .412 | .580 |
| RAN letters | 19.43 (3.09) | 20.59 (3.02) | 23.00 (4.12) | 23.45 (5.36) | <.001 | .354 | .683 |
| Reading comprehension | 39.19 (7.38) | 48.32 (9.47) | 67.05 (24.94) | 65.50 (18.49) | <.001 | .302 | .141 |
| Phoneme deletion | 94.32 (5.25) | 89.51 (13.17) | 73.08 (25.90) | 75.52 (27.49) | <.001 | .794 | .406 |
| Spoonerisms (phonemes) | 84.69 (19.73) | 76.30 (27.30) | 48.05 (37.42) | 50.00 (35.48) | <.001 | .634 | .437 |
| Spoonerisms (syllables) | 73.02 (27.63) | 71.21 (23.11) | 50.76 (30.64) | 40.15 (29.39) | <.001 | .298 | .463 |
| Orthographic awareness | 0.585 (0.132) | 0.476 (0.141) | 0.352 (0.128) | 0.317 (0.129) | <.001 | .013 | .196 |
| Perception speed | 4.76 (1.95) | 3.95 (1.29) | 3.32 (2.21) | 2.82 (1.76) | .002 | .101 | .697 |
| Digit span forward | 6.57 (1.94) | 7.27 (2.23) | 5.45 (1.87) | 5.27 (1.67) | <.001 | .542 | .291 |
| Digit span backward | 6.81 (1.99) | 7.50 (2.15) | 5.36 (1.84) | 4.77 (1.15) | <.001 | .914 | .105 |
| Data quality |  |  |  |  |  |  |  |
| Individual T1-weighted MRI (vs. SPM8 template), n/N (%) | 16/21 (76%) | 20/22 (91%) | 17/22 (77%) | 20/22 (91%) | 1.000 | .132 | .962 |
| Retained AV trials | 124.48 (2.84) | 124.05 (4.72) | 122.36 (14.26) | 123.55 (3.89) | .445 | .826 | .637 |
| Retained V trials | 125.19 (2.50) | 124.45 (5.84) | 123.18 (12.40) | 124.77 (2.91) | .583 | .781 | .450 |
| Retained A trials | 125.29 (2.65) | 123.27 (5.58) | 122.45 (13.45) | 123.23 (3.44) | .383 | .706 | .398 |
| Connectivity values excluded as outliers (%) | 2.51 (1.61) | 2.48 (1.57) | 4.02 (2.58) | 1.70 (1.41) | 0.356 | 0.004 | 0.005 |

**Note.** Values are M (SD) unless otherwise noted. p (group), p (sex), p (group × sex) are from a 2 (group: CON, DYS) × 2 (sex: F, M) ANOVA for continuous measures; the T1 row is tested with a chi-square test for the group and sex main effects (group: χ²=0.00, p=1.000; sex: χ²=2.27, p=.132) and a logistic regression (template use ~ group × sex) for the interaction (z=-0.05, p=.962). Retained trials are the artifact-free trials entering the MVAR models and are identical for the early and late windows (range 59–128; all participants above the 30-trial minimum). Across conditions (linear mixed model, Kenward-Roger): condition F(2, 166) = 5.49, p = .005 (differences < 1 trial; AV vs V p = .012, V vs A p = .011, AV vs A p = .87, Holm). "Connectivity values excluded as outliers" is the percentage of each participant's connection × time-window × frequency-band × condition values removed by the interquartile outlier rejection described in Methods.

### **Permutation-based validation**

The three research questions i.e., the canonical AV-integration network, dyslexia reorganization and sex-specific dyslexia reorganization were validated against a permutation-based null distribution (see Figure S1). All three permutation tests refit the identical linear mixed model used for the primary analysis (Kenward-Roger corrected) at every permutation, together with the same one-sided paired t-tests used for the conjunction criterion in the primary analysis – i.e., the observed data and all permutations were evaluated with exactly the same statistical procedure throughout, with no approximation. Empirical p-values were calculated as the proportion of permutations in which the null connection count was ≥ the observed count. Following Phipson & Smyth (2010), p-values of 0 are reported as p < 1/(n_perm + 1) = p < .001. Per-permutation connection counts and full per-connection null distributions are deposited on OSF.

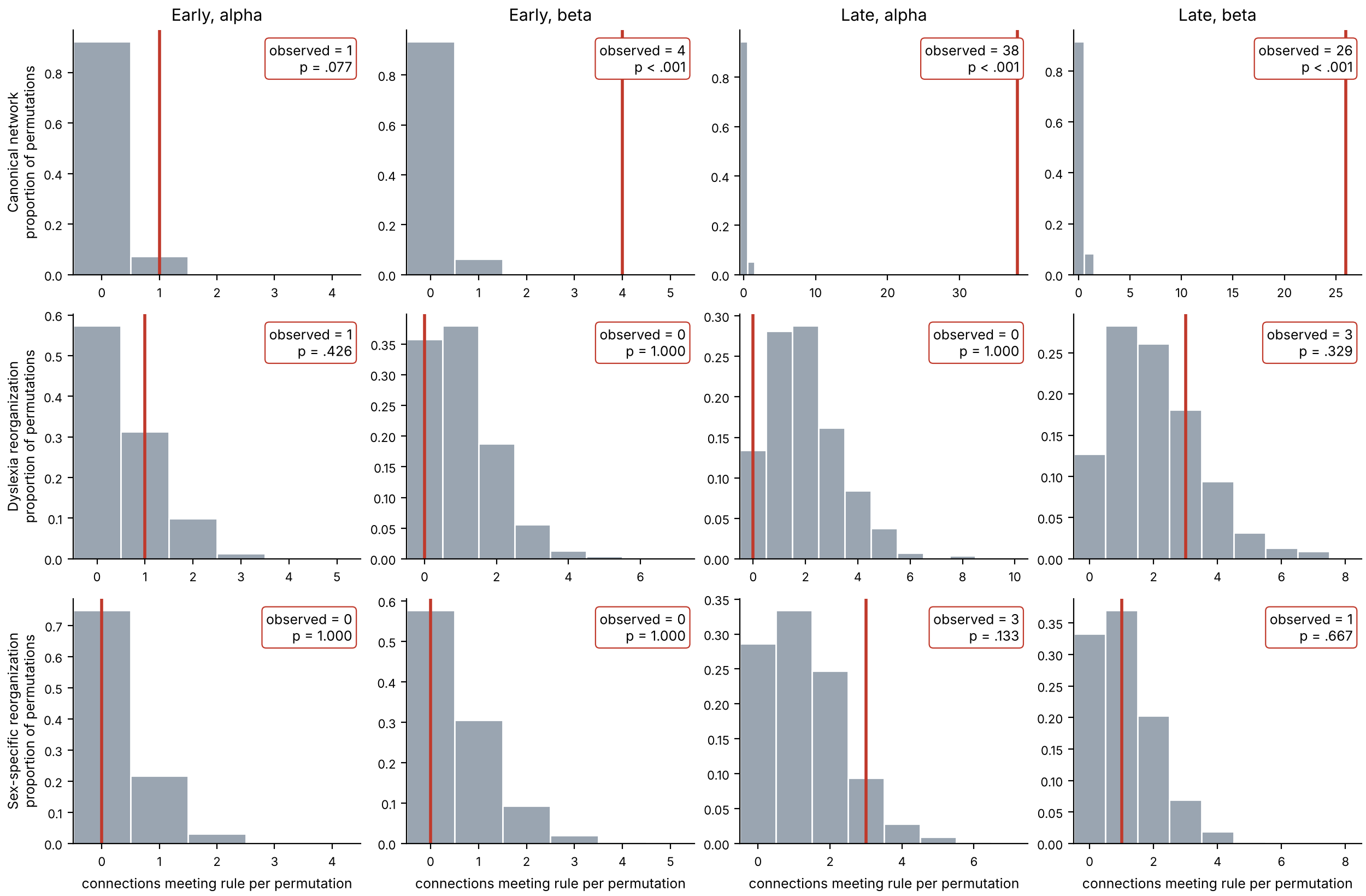

**Figure S1. Permutation null distributions for the three research questions.** Each panel shows the distribution of the number of connections (of 56) meeting the full detection criterion across 1,000 permutations, for one research question (rows: Q1, Q2, Q3) by time window x frequency band (columns). The red line marks the observed count in the real data.

**Connections showing interactions, but not meeting other criteria**

Table S2a. Connections with a significant condition × group interaction, not meeting the AV-specificity conjunction in one group.

| **Window/band** | **Connection** | **Condition × Group** | **Post-hoc** |
| --- | --- | --- | --- |
| Beta 25-125 | LSTC→RSTC | F(2,160.5)=4.98, p=0.008, η²p=0.058 | CON V>A p=0.039; CON V>AV p=0.019; DYS AV>V p=0.037; AV CON>DYS p=0.039 |
| Beta 25-125 | LV1→RV1 | F(2,160.5)=3.18, p=0.044, η²p=0.038 | DYS V>A p<0.001; DYS V>AV p=0.022; V CON>DYS p=0.045 |
| Beta 25-125 | RA1→RSTC | F(2,155.5)=3.53, p=0.032, η²p=0.043 | CON V>A p=0.037; DYS AV>V p=0.033 |
| Beta 25-125 | RV1→LA1 | F(2,161.4)=4.08, p=0.019, η²p=0.048 | CON AV>V p=0.044; DYS V>A p=0.005; V CON>DYS p=0.024 |
| Alpha 25-125 | LSTC→RSTC | F(2,158.2)=3.29, p=0.040, η²p=0.040 | CON V>AV p=0.010; AV CON>DYS p=0.022 |
| Alpha 25-125 | LV1→RA1 | F(2,159.9)=4.37, p=0.014, η²p=0.052 | DYS AV>A p=0.001; AV CON>DYS p=0.015 |
| Alpha 25-125 | RSTC→RA1 | F(2,153.5)=3.14, p=0.046, η²p=0.039 | CON V>AV p=0.042 |
| Alpha 25-125 | RSTC→RPFC | F(2,161.0)=4.74, p=0.010, η²p=0.056 | CON V>A p=0.024; DYS A>AV p=0.030; A CON>DYS p=0.045 |
| Alpha 100-200 | LV1→LPFC | F(2,163.3)=3.11, p=0.047, η²p=0.037 | CON AV>V p<0.001; CON AV>A p<0.001; DYS AV>V p<0.001; DYS AV>A p=0.001; AV DYS>CON p=0.002 |
| Alpha 100-200 | RPFC→LSTC | F(2,160.0)=3.19, p=0.044, η²p=0.038 | CON A>V p<0.001; CON AV>V p<0.001; DYS AV>V p=0.002; A DYS>CON p=0.013; AV DYS>CON p=0.006 |

**Note.** F (df), p and η²p are from the Kenward-Roger corrected Type III test of the condition × group interaction term (collapsed over sex). Post-hoc: significant (p<.05) simple-effects contrasts from the same model, estimated marginal means (emmeans); NS = no simple-effects contrast reached p<.05 despite the significant omnibus interaction.

Table S2b. Connections with a significant condition × group × sex interaction, not meeting other criteria.

| **Window/band** | **Connection** | **Condition × Group × Sex** | **Condition × Group (by sex)** | **Post-hoc** |
| --- | --- | --- | --- | --- |
| Beta 25-125 | LA1→RV1 | F(2,163.1)=5.76, p=0.004, η²p=0.066 | F(2,80.5)=4.37, p=0.016 (F) | F_DYS V>AV p=0.013; F_AV DYS>CON p=0.017 |
| Beta 25-125 | RPFC→RA1 | F(2,160.5)=3.06, p=0.049, η²p=0.037 | F(2,77.3)=4.59, p=0.013 (F) | F_CON V>A p=0.006 |
| Alpha 100-200 | LPFC→LA1 | F(2,156.5)=5.68, p=0.004, η²p=0.068 | F(2,72.7)=4.09, p=0.021 (F) | F_DYS A>V p<0.001; F_DYS AV>V p<0.001; F_DYS AV>A p=0.045; F_AV CON>DYS p=0.005 |
| Alpha 100-200 | RSTC→RV1 | F(2,158.2)=5.66, p=0.004, η²p=0.067 | F(2,77.3)=5.54, p=0.006 (F) | F_DYS A>V p<0.001; F_DYS A>AV p<0.001; F_A CON>DYS p<0.001 |

**Note.** "Condition × Group × Sex" column: Kenward-Roger Type III test of the three-way interaction term (full model). "Condition × Group (by sex)" column: the condition × group interaction fit within the sex shown in parentheses, the sex in which the three-way interaction was driven. Post-hoc: significant (p<.05) simple-effects contrasts from that within-sex model, prefixed with that sex (F_/M_); NS = no simple-effects contrast reached p<.05.

### **Brain-behavior correlations**

Table S3. Brain-behavior correlations for the six connections of the two exploratory families (late beta-band condition × group; late alpha-band condition × group × sex), in both males and females.

| **Connection** | **Window/band** | **Behavior** | **Sex** | **N** | **ρ (all)** | **p** | **pFDR** | **ρ (CON)** | **p** | **pFDR** | **ρ (DYS)** | **p** | **pFDR** | **z (group)** | **p** | **pFDR** | **z (sex)** | **p** | **pFDR** |
| --- | --- | --- | --- | --- | --- | --- | --- | --- | --- | --- | --- | --- | --- | --- | --- | --- | --- | --- | --- |
| LPFC→RPFC | Late beta | Pseudoword reading | M | 44 | 0.200 | 0.2107 | 0.3160 | 0.071 | 0.7675 | 0.7817 | 0.346 | 0.1345 | 0.1815 | 0.848 | 0.3966 | 0.4796 | 0.963 | 0.3357 | 0.3357 |
|  |  |  | F | 41 | -0.023 | 0.8903 | 0.8903 | -0.161 | 0.5097 | 0.7646 | -0.005 | 0.9830 | 0.9830 | 0.437 | 0.6618 | 0.7461 |  |  |  |
| LPFC→RPFC | Late beta | Multisensory integration | M | 44 | 0.015 | 0.9280 | 0.9280 | 0.120 | 0.6153 | 0.9116 | -0.153 | 0.5198 | 0.5198 | -0.800 | 0.4238 | 0.4275 | 1.763 | 0.0780 | 0.2340 |
|  |  |  | F | 41 | -0.379 | **0.0191** | 0.0573 | -0.470 | **0.0420** | 0.1260 | -0.193 | 0.4420 | 0.7877 | 0.876 | 0.3809 | 0.5714 |  |  |  |
| RV1→LPFC | Late beta | Pseudoword reading | M | 44 | 0.299 | 0.0576 | 0.1728 | 0.066 | 0.7817 | 0.7817 | 0.511 | **0.0212** | 0.0636 | 1.453 | 0.1462 | 0.4386 | 1.212 | 0.2257 | 0.3357 |
|  |  |  | F | 43 | 0.029 | 0.8609 | 0.8903 | 0.030 | 0.9019 | 0.9019 | -0.149 | 0.5316 | 0.7974 | -0.517 | 0.6051 | 0.7461 |  |  |  |
| RV1→LPFC | Late beta | Multisensory integration | M | 44 | 0.130 | 0.4175 | 0.9280 | -0.190 | 0.4214 | 0.9116 | 0.314 | 0.1773 | 0.3108 | 1.510 | 0.1310 | 0.3930 | 0.584 | 0.5595 | 0.7279 |
|  |  |  | F | 43 | -0.004 | 0.9808 | 0.9808 | -0.230 | 0.3439 | 0.5158 | 0.091 | 0.7040 | 0.7877 | 0.933 | 0.3510 | 0.5714 |  |  |  |
| RV1→RSTC | Late beta | Pseudoword reading | M | 43 | 0.087 | 0.5939 | 0.5939 | 0.076 | 0.7582 | 0.7817 | 0.311 | 0.1815 | 0.1815 | 0.707 | 0.4796 | 0.4796 | 1.815 | 0.0694 | 0.2082 |
|  |  |  | F | 42 | -0.326 | **0.0431** | 0.1293 | -0.371 | 0.1177 | 0.3531 | -0.269 | 0.2663 | 0.7974 | 0.324 | 0.7461 | 0.7461 |  |  |  |
| RV1→RSTC | Late beta | Multisensory integration | M | 43 | 0.048 | 0.7700 | 0.9280 | 0.027 | 0.9116 | 0.9116 | 0.295 | 0.2072 | 0.3108 | 0.793 | 0.4275 | 0.4275 | -0.348 | 0.7279 | 0.7279 |
|  |  |  | F | 42 | 0.129 | 0.4356 | 0.6534 | 0.130 | 0.5946 | 0.5946 | 0.066 | 0.7877 | 0.7877 | -0.183 | 0.8545 | 0.8545 |  |  |  |
| LSTC→RA1 | Late alpha | Pseudoword reading | M | 42 | -0.110 | 0.5044 | 0.5044 | 0.055 | 0.8238 | 0.8238 | -0.237 | 0.3277 | 0.8161 | -0.840 | 0.4011 | 0.6016 | 0.710 | 0.4775 | 0.7163 |
|  |  |  | F | 43 | -0.270 | 0.0919 | 0.2757 | -0.161 | 0.5107 | 0.8172 | -0.405 | 0.0763 | 0.1760 | -0.768 | 0.4423 | 0.6635 |  |  |  |
| LSTC→RA1 | Late alpha | Multisensory integration | M | 42 | -0.069 | 0.6772 | 0.8636 | 0.127 | 0.6057 | 0.8676 | -0.451 | 0.0528 | 0.0792 | -1.733 | 0.0830 | 0.1245 | 0.082 | 0.9351 | 0.9351 |
|  |  |  | F | 43 | -0.088 | 0.5902 | 0.5902 | -0.402 | 0.0879 | 0.0879 | 0.186 | 0.4313 | 0.4313 | 1.765 | 0.0775 | 0.0775 |  |  |  |
| RPFC→LSTC | Late alpha | Pseudoword reading | M | 44 | 0.250 | 0.1152 | 0.3456 | 0.453 | **0.0447** | 0.1341 | 0.056 | 0.8161 | 0.8161 | -1.263 | 0.2064 | 0.6016 | 0.907 | 0.3644 | 0.7163 |
|  |  |  | F | 40 | 0.041 | 0.8093 | 0.8093 | -0.001 | 0.9986 | 0.9986 | 0.127 | 0.6036 | 0.6036 | 0.351 | 0.7257 | 0.7257 |  |  |  |
| RPFC→LSTC | Late alpha | Multisensory integration | M | 44 | 0.028 | 0.8636 | 0.8636 | 0.472 | **0.0354** | 0.1062 | -0.574 | **0.0081** | **0.0243** | -3.403 | **0.0007** | **0.0021** | 1.061 | 0.2887 | 0.8661 |
|  |  |  | F | 40 | -0.219 | 0.1925 | 0.4617 | -0.664 | **0.0036** | **0.0108** | 0.385 | 0.1038 | 0.3114 | 3.295 | **0.0010** | **0.0030** |  |  |  |
| RSTC→LPFC | Late alpha | Pseudoword reading | M | 43 | 0.150 | 0.3546 | 0.5044 | 0.128 | 0.6013 | 0.8238 | 0.083 | 0.7292 | 0.8161 | -0.132 | 0.8949 | 0.8949 | 0.064 | 0.9493 | 0.9493 |
|  |  |  | F | 39 | 0.135 | 0.4311 | 0.6467 | -0.148 | 0.5448 | 0.8172 | 0.407 | 0.1173 | 0.1760 | 1.558 | 0.1192 | 0.3576 |  |  |  |
| RSTC→LPFC | Late alpha | Multisensory integration | M | 43 | -0.133 | 0.4132 | 0.8636 | 0.041 | 0.8676 | 0.8676 | -0.281 | 0.2293 | 0.2293 | -0.948 | 0.3430 | 0.3430 | 0.179 | 0.8580 | 0.9351 |
|  |  |  | F | 39 | -0.175 | 0.3078 | 0.4617 | -0.497 | **0.0305** | **0.0458** | 0.240 | 0.3713 | 0.4313 | 2.114 | **0.0345** | 0.0518 |  |  |  |

### Note: ρ (all): partial Spearman correlation within that sex, adjusted for age, nonverbal IQ, group. ρ (CON), ρ (DYS): partial Spearman correlations within group and sex, adjusted for age, nonverbal IQ. z (group): Fisher's r-to-z test, ρ (CON) vs. ρ (DYS), within that sex. z (sex): Fisher's r-to-z test. pFDR: Benjamini-Hochberg-corrected p-values, computed across the connections of each family, separately for each behavioural outcome and sex. Bold: < .05.

### **Sensitivity analysis excluding trials with early responses (late window)**

Even though most RT fell between 200-400 ms, the late window (100–200 ms) may overlap with response preparation. To test whether the late-window results depend on trials with fast responses (i.e., before 200 ms after stimulus onset), we re-estimated DTF in the late window (alpha and beta bands) and re-ran all analyses after excluding such trials. The early window (25–125 ms) was not re-estimated because responses before 125 ms were practically absent (25, 33 and 14 trials in total across all participants for AV, V and A, respectively; at most 5 per participant and condition). The proportion of excluded trials was compared between conditions, groups and sexes with a linear mixed model (condition × group × sex, participant as random intercept, Kenward-Roger tests) and 2 × 2 ANOVAs within each condition. One participant (control male) had fewer than 30 trials in at least one condition after the exclusion and was therefore not included, so analyses are based on 86 participants. Results are summarized in Table S5.

Responses before 200 ms occurred on 19.2% of AV, 10.9% of A and 4.3% of V trials (condition: F(2, 164) = 91.17, p < .001), but did not differ between groups (F(1, 82) = 0.27, p = .606) or sexes (F(1, 82) = 0.41, p = .523), and did not interact with condition (condition × group: p = .317; condition × sex: p = .421), group × sex (p = .440) or condition × group × sex (p = .114; Table S4). After excluding these trials, on average 100 AV, 110 A and 119 V trials per participant remained (condition: F(2, 164) = 95.13, p < .001), without group or sex differences (all p > .1; Table S4).

Table S4. Early responses (< 200 ms) and retained trials in the late window, by group and sex.

| **Measure** | **CON-F (N=21)** | **CON-M (N=21)** | **DYS-F (N=22)** | **DYS-M (N=22)** | **p (group)** | **p (sex)** | **p (group × sex)** |
| --- | --- | --- | --- | --- | --- | --- | --- |
| Trials with response < 200 ms (% of trials) |  |  |  |  |  |  |  |
| Visual | 4.0 (7.6) | 5.3 (9.0) | 3.7 (9.0) | 4.5 (5.4) | .746 | .526 | .914 |
| Auditory | 11.9 (13.7) | 10.4 (13.2) | 9.1 (15.9) | 12.4 (12.4) | .876 | .765 | .425 |
| Audiovisual | 21.4 (20.4) | 20.5 (18.9) | 13.5 (18.9) | 21.5 (19.1) | .416 | .404 | .292 |
| Retained trials after exclusion (n) |  |  |  |  |  |  |  |
| Visual | 120.24 (9.82) | 118.19 (13.71) | 118.68 (15.76) | 119.36 (6.77) | .941 | .793 | .600 |
| Auditory | 110.62 (16.99) | 110.86 (18.22) | 111.45 (23.06) | 108.77 (15.17) | .877 | .762 | .717 |
| Audiovisual | 98.29 (24.48) | 99.29 (23.63) | 105.95 (26.47) | 98.09 (22.05) | .537 | .513 | .399 |

**Note.** Values are M (SD).

*Canonical network.* The canonical network was largely retained: 34 of the 38 late-alpha connections (lost: LA1→RV1, LPFC→RV1, RPFC→LSTC, RSTC→LA1; gained: LA1→RA1, LPFC→LSTC, RA1→LA1, RA1→LPFC) and 25 of the 26 late-beta connections (lost: RSTC→RV1) were retained, and seven further late-beta connections were gained (LSTC→LA1, RPFC→LA1, RPFC→RSTC, RPFC→RV1, RSTC→RA1, RSTC→RPFC, RV1→RPFC), giving 38 and 32 connections, respectively.

*Group-dependent patterns (condition × group).* The condition × group patterns did not exceed the permutation-based chance baseline in the main analysis and did not do so here either (late alpha: 1 connection, LPFC→RPFC, AV-specific in controls only, p = .851; late beta: 2 connections, RV1→RSTC, AV-specific in controls only, and RA1→RPFC, in dyslexic readers only, p = .596). Of the three late-beta connections of the main analysis, RV1→RSTC retained its classification, whereas LPFC→RPFC and RV1→LPFC no longer showed a condition × group interaction.

*Sex-associated patterns (condition × group × sex).* The condition × group × sex interaction remained significant for all three late-alpha connections of interest (LSTC→RA1, p = .005; RPFC→LSTC, p < .001; RSTC→LPFC, p < .001) but not for LSTC→LPFC in the late beta window (p = .168). LSTC→RA1 (AV-specific in control males) and RSTC→LPFC (AV-specific in dyslexic females) still met the criterion of AV-specificity in one group only, whereas RPFC→LSTC no longer did (AV > A in control males, p = .073; condition × group interaction in females, p = .052). Two connections thus met all criteria of the condition × group × sex test, a count that, as in the main analysis, did not exceed the permutation-based chance baseline (null mean 1.35; p = .396).

*Brain-behavior correlations.* The association of RPFC→LSTC connectivity with multisensory integration magnitude was preserved in dyslexic males (ρ = −.65, pFDR = .006) and still differed significantly from that in control males (pFDR = .006), whereas the associations in control males (ρ = .32, pFDR = .628) and control females (ρ = −.47, pFDR = .163), and that of RSTC→LPFC in control females (ρ = −.30, pFDR = .214), were no longer significant after FDR correction. The signs of all four RPFC→LSTC correlations were unchanged (positive in control males and dyslexic females, negative in dyslexic males and control females). Within the late beta family, a between-sex difference in the association of RV1→LPFC connectivity with pseudoword reading survived correction (pooled: pFDR = .047; dyslexic readers: pFDR = .017), which was not observed in the full sample.

*Summary.* The canonical network, the condition × group × sex interactions and the association in dyslexic males do not depend on trials with early responses, whereas the within-group classification of individual connections and the associations in control participants are sensitive to their exclusion.

Table S5. Results in the full sample and in the two sensitivity analyses (without trials with early responses; without participants modeled with the template MRI).

| Result | Full data | Without early responses | Without template-MRI participants |
| --- | --- | --- | --- |
| Participants analysed | 87 | 86 | 73 |
| Canonical connections, early alpha | 1 (p = .077) | not re-estimated | 1 (1 shared) |
| Canonical connections, early beta | 4 (p < .001) | not re-estimated | 5 (3 shared) |
| Canonical connections, late alpha | 38 (p < .001) | 38 (34 shared) | 30 (29 shared) |
| Canonical connections, late beta | 26 (p < .001) | 32 (25 shared) | 21 (20 shared) |
| Condition × group connections, early alpha | 1 (LSTC→LV1, control only; p = .426) | not re-estimated | 1 (LSTC→LV1, control only) |
| Condition × group connections, early beta | 0 (p = 1.000) | not re-estimated | 1 (LPFC→RSTC, dyslexic only) |
| Condition × group connections, late alpha | 0 (p = 1.000) | 1 (LPFC→RPFC, control only; p = .851) | 2 (RPFC→LSTC, RV1→RSTC, control only) |
| Condition × group connections, late beta | 3 (LPFC→RPFC, RV1→LPFC, RV1→RSTC, control only; p = .329) | 2 (RV1→RSTC, control only; RA1→RPFC, dyslexic only; p = .596) | 3 (LPFC→RPFC, LSTC→RSTC, RV1→RSTC, control only) |
| Condition × group × sex interaction, LSTC→RA1 | p = .004 | p = .005 | p = .006 |
| Condition × group × sex interaction, RPFC→LSTC | p < .001 | p < .001 | p < .001 |
| Condition × group × sex interaction, RSTC→LPFC | p < .001 | p < .001 | p = .027 |
| Condition × group × sex interaction, LSTC→LPFC (late beta) | p = .043 | p = .168 | p = .421 |
| Classification, LSTC→RA1 | CON-only (males) | CON-only (males) | CON-only (males) |
| Classification, RPFC→LSTC | CON-only (males); DYS-only (females) | Not classified (males: AV > A in control males, p = .073; females: condition × group, p = .052) | CON-only (males); DYS-only (females) not retained |
| Classification, RSTC→LPFC | DYS-only (females) | DYS-only (females) | DYS-only (females) |
| Classification, LSTC→LPFC (late beta) | CON-only (males) | Not classified (condition × group × sex, p = .168) | Not classified (condition × group × sex, p = .421) |
| Connections meeting all criteria, late alpha, condition × group × sex | 3 (p = .133) | 2 (p = .396) | 4 (permutation test not repeated) |
| RPFC→LSTC vs. multisensory integration magnitude, control males | ρ = .47, pFDR = .106 | ρ = .32, pFDR = .628 | ρ = .61, pFDR = .023 |
| RPFC→LSTC vs. multisensory integration magnitude, dyslexic males | ρ = −.57, pFDR = .024 | ρ = −.65, pFDR = .006 | ρ = −.53, pFDR = .068 |
| RPFC→LSTC vs. multisensory integration magnitude, control females | ρ = −.66, pFDR = .011 | ρ = −.47, pFDR = .163 | ρ = −.88, pFDR < .001 |
| RPFC→LSTC vs. multisensory integration magnitude, dyslexic females | ρ = .38, pFDR = .311 | ρ = .26, pFDR = .507 | ρ = .35, pFDR = .329 |
| RSTC→LPFC vs. multisensory integration magnitude, control females | ρ = −.50, pFDR = .046 | ρ = −.30, pFDR = .214 | ρ = −.48, pFDR = .084 |
| RV1→RSTC vs. pseudoword reading, females (pooled; late beta family) | ρ = −.33, pFDR = .129 | ρ = −.23, pFDR = .396 | ρ = −.60, pFDR = .002 |

Note. Permutation p-values refer to the permutation-based chance baseline (1,000 permutations); permutation tests were not repeated for the template-MRI analysis. Condition × group connections: AV-specific in one group only. Brain-behavior values are partial Spearman correlations controlling for age, nonverbal IQ and (for pooled tests) group, with Benjamini-Hochberg correction within the late-alpha family (RV1→RSTC: late-beta family). The early window was not re-estimated in the early-response analysis.

### **Missing-data patterns**

DTF values were screened for outliers separately for each connection, time window, frequency band, and condition (interquartile range, k = 3; see Methods). We tested whether the resulting exclusion rate differed by condition, group, and sex, separately within each time window × frequency band (Table S6).

Exclusion did not differ by condition in any window/band (all p ≥ .137; late alpha: χ²(2) = 3.98, p = .137: aud 3.41%, vis 2.75%, mul 3.30%). Exclusion differed by group in the late beta window (dyslexic higher than control, p = .018) but not in the other windows (early beta p = .185; early alpha p = .274; late alpha p = .487), and by sex in all four windows (females higher than males in the early beta, late beta and late alpha windows, all p < .001; males higher than females in the early alpha window, p = .017). A formal test of the group × sex interaction (logistic regression on each value's exclusion status) was significant in every window/band (all p ≤ .023), reflecting elevated exclusion in the dyslexic-female cell in three of the four windows/bands (3.84% in the early beta, 3.87% in the late beta and 4.84% in the late alpha window); in the early alpha window the pattern differed (control males 3.90%, dyslexic females 3.54%, dyslexic males 2.54%, control females 1.50%). The late alpha window, which contains most of the sex-associated connections, showed the highest exclusion rate in the dyslexic-female cell (4.84%).

Table S6. Outlier exclusion rate (%) by group and sex, separately within each time window × frequency band.

| **Time window, band** | **CON females (%)** | **CON males (%)** | **DYS females (%)** | **DYS males (%)** | **p group** | **p sex** | **p group × sex** |
| --- | --- | --- | --- | --- | --- | --- | --- |
| Early (25-125 ms), Beta | 2.83 | 1.76 | 3.84 | 1.43 | 0.185 | <0.001 | 0.023 |
| Early (25-125 ms), Alpha | 1.50 | 3.90 | 3.54 | 2.54 | 0.274 | 0.017 | <0.001 |
| Late (100-200 ms), Beta | 2.30 | 1.57 | 3.87 | 1.16 | 0.018 | <0.001 | <0.001 |
| Late (100-200 ms), Alpha | 3.40 | 2.71 | 4.84 | 1.68 | 0.487 | <0.001 | <0.001 |

**Note.** Percentages are the share of connectivity values excluded as outliers (all 56 connections × 3 conditions × participants) in each group × sex cell. p group and p sex: chi-square tests; p group × sex: interaction term from a logistic regression (excluded ~ group × sex).

### **Template-MRI sensitivity analysis**

Fourteen participants (7 CON: 5 females, 2 males; 7 DYS: 5 females, 2 males) had no individual T1-weighted scan and used an SPM8 template for head modeling. To assess whether this affected the reported findings, we re-ran all analyses after excluding these 14 participants, so that analyses are based on 73 participants (16 control and 17 dyslexic females; 20 control and 20 dyslexic males). The permutation tests were not repeated for this analysis, so counts of connections are reported descriptively. Results are summarized in Table S5.

*Canonical network.* The canonical network was largely retained. In the early window, the single alpha-band connection (LV1→RSTC) and 3 of the 4 beta-band connections were retained (lost: LV1→LSTC; gained: LPFC→LV1 and LV1→LPFC), giving 1 and 5 connections, respectively. In the late alpha window, 29 of the 38 connections were retained (lost: LA1→RV1, LPFC→RPFC, LPFC→RV1, LSTC→LA1, LSTC→RA1, RA1→LSTC, RSTC→LA1, RSTC→RA1, RV1→RA1; gained: LPFC→LSTC), and in the late beta window 20 of the 26 (lost: LA1→RSTC, LPFC→RA1, LSTC→LPFC, LSTC→LV1, RPFC→LV1, RSTC→RV1; gained: RPFC→RV1), giving 30 and 21 connections, respectively.

*Group-dependent patterns (condition × group).* LSTC→LV1 in the early alpha window (p = .005; full sample: p = .002), and LPFC→RPFC (p = .015) and RV1→RSTC (p = .026) in the late beta window retained their classification as AV-specific in controls only, whereas RV1→LPFC no longer showed a condition × group interaction. Further connections met the one-group-only criterion in the reduced sample but not in the full sample (controls only: RPFC→LSTC and RV1→RSTC in the late alpha window, LSTC→RSTC in the late beta window; dyslexic readers only: LPFC→RSTC in the early beta window).

*Sex-associated patterns (condition × group × sex).* In the late alpha window, LSTC→RA1 (AV-specific in control males; condition × group × sex p = .006) and RSTC→LPFC (AV-specific in dyslexic females; p = .027) retained their classification, and RPFC→LSTC (p < .001) retained its classification as AV-specific in control males, whereas its classification as AV-specific in dyslexic females was not retained. LSTC→LPFC (late beta, control males) no longer showed a condition × group × sex interaction (p = .421). Additional connections met the sex-associated criteria in the reduced sample only (RA1→LSTC in the late alpha window and RSTC→LPFC in the late beta window, both AV-specific in dyslexic females). Four connections thus met all criteria in the late alpha window (LSTC→RA1, RA1→LSTC, RPFC→LSTC, RSTC→LPFC). The reduced sample had considerably lower power for the three-way interaction (female cells: 16 control and 17 dyslexic participants, vs. 21 and 22 in the full sample).

*Brain-behavior correlations.* The opposite-direction associations of RPFC→LSTC connectivity with multisensory integration magnitude were preserved. In males, the association was positive in control males (ρ = .61, pFDR = .023) and negative in dyslexic males (ρ = −.53, pFDR = .068), and the two correlations differed significantly (pFDR = .001). In females, the association was negative in control females (ρ = −.88, pFDR < .001) and positive, but not significant, in dyslexic females (ρ = .35, pFDR = .329), with a significant group difference (pFDR < .001). The association of RSTC→LPFC connectivity in control females was no longer significant (ρ = −.48, pFDR = .084). Within the late beta family, an association of RV1→RSTC connectivity with pseudoword reading in females survived correction (pooled: ρ = −.60, pFDR = .002), as did its between-sex difference (pFDR = .008), which was not observed in the full sample.

*Summary.* The canonical network and the opposite-direction associations of RPFC→LSTC connectivity with multisensory integration magnitude were largely retained, whereas the classification of individual condition × group connections and of some sex-associated connections changed, in the context of reduced power.

**MVAR model quality and number of trials**

MVAR model fit was quantified with the residual variance (Vr; lower values indicate better fit). Models were estimated from the artifact-free trials in Table S1, which were the same in both windows. Mean Vr was 0.393 (SD = 0.042) in the early and 0.393 (SD = 0.044) in the late window (Table S7). In the early window Vr did not depend on condition (F(2, 166) = 1.38, p = .254), group, sex, or their interactions (all p ≥ .058). In the late window Vr differed between conditions (F(2, 166) = 205.4, p < .001): fit was best for AV (0.375), intermediate for A (0.386) and poorest for V (0.419), all pairwise comparisons p < .001 (Holm). This effect was present in both sexes (all p ≤ .007) but was stronger in females (condition × sex: F(2, 166) = 7.23, p < .001), because Vr in AV and A was lower in females than in males, whereas V was identical. Crucially for the interpretation of the AV-specific connectivity, the fit was thus not poorer in the AV condition. Model fit did not differ between the dyslexic and control groups (group: F(1, 83) = 0.08, p = .777; condition × group: F(2, 166) = 0.82, p = .443; condition × group × sex: p = .732). Group × sex was significant (F(1, 83) = 4.11, p = .046), reflecting lower Vr in dyslexic females than dyslexic males (p = .024; controls: p = .565), while group differences within each sex were not significant (females p = .108, males p = .218). The same pattern was obtained in the late window after excluding trials with early responses (condition: F(2, 164) = 218.5, p < .001; group p = .852; condition × group p = .871; group × sex p = .033).

**Table S7. MVAR residual variance (Vr) by condition and statistical tests.**

| **Window** | **Vr AV** | **Vr V** | **Vr A** | **p (condition)** | **p (group)** | **p (sex)** | **p (condition × group)** | **p (condition × sex)** | **p (group × sex)** | **p (condition × group × sex)** |
| --- | --- | --- | --- | --- | --- | --- | --- | --- | --- | --- |
| Early 25–125 ms (n = 87) | 0.393 (0.042) | 0.393 (0.042) | 0.395 (0.042) | .254 | .881 | .891 | .163 | .967 | .058 | .196 |
| Late 100–200 ms (n = 87) | 0.375 (0.039) | 0.419 (0.039) | 0.386 (0.041) | <.001 | .777 | .231 | .443 | <.001 | .046 | .732 |
| Late 100–200 ms, early responses excluded (n = 86) | 0.372 (0.036) | 0.418 (0.036) | 0.384 (0.038) | <.001 | .852 | .071 | .871 | <.001 | .033 | .319 |

Note. Vr values are M (SD). p-values are from a linear mixed model (condition × group × sex, random intercept for participant; Kenward-Roger).
